# Hippocampal Slow Theta Tracks Successful Cue-Guided Associative Memory Retrieval

**DOI:** 10.64898/2026.12.07.771995

**Authors:** Ruoyi Cao, Noa Herz

## Abstract

The hippocampus supports relational memory, allowing a partial cue to bring associated information back to mind, yet the neural activity underlying this process in humans remains poorly understood. One possibility is that hippocampal theta oscillations specifically support the recovery of learned associations, rather than reflecting retrieval success per se. We tested this hypothesis using intracranial recordings from the hippocampus of 69 patients with epilepsy who performed a verbal paired-associates task (n = 32) or a spatial memory task (n = 37). Using irregular-resampling auto-spectral analysis (IRASA), we separated oscillatory activity from the broadband aperiodic component of the power spectrum. In both tasks, slow-theta oscillatory power (3 ≤ f < 5 Hz) increased within the ∼500 ms preceding correct, relative to incorrect, cue-guided responses and subsided after vocalization onset. In the spatial task, which included both free recall and cued recall of the same studied items, the relationship between slow-theta power and retrieval success was stronger during cued than during free recall. Slow-theta power remained higher during cued recall even for items that participants had already retrieved during free recall, suggesting that it tracks recovery of the learned association beyond the accessibility of the item itself. No comparable interaction was observed for fast-theta/alpha oscillatory power (5 ≤ f < 12 Hz) or for aperiodic activity. These findings identify hippocampal slow-theta oscillations as a neural marker of successful relational retrieval, rather than of retrieval success in general.

**Significance Statement:** Returning to a familiar place can bring back memories of what happened there. This form of cue-guided retrieval depends on the hippocampus, but the neural activity that supports it in humans remains poorly understood. Recording directly from the hippocampus of patients performing verbal or spatial memory tasks, we found that slow-theta oscillatory power (3 ≤ f < 5 Hz) increased before successful cue-guided retrieval of learned associations. In the spatial task, this increase was stronger during cued than during free recall of the same items, even for items that had already been recalled, a difference not observed for higher-frequency oscillations or for aperiodic activity. These findings identify hippocampal slow-theta oscillations as a neural marker of successful relational retrieval in humans.

## Introduction

Episodic memory depends not only on remembering individual elements of an experience, but on recovering the relationships among them. Relational memory-the ability to bind items to their spatial, temporal, or other contextual information-allows a partial cue to trigger recovery of associated information (Cohen and Eichenbaum, 1993; Mayes et al., 2007). The hippocampus is thought to play a central role in this process, supporting the formation and retrieval of relational representations that extend beyond memory for individual items (Davachi and Wagner, 2002; Davachi, 2006). Although the hippocampal contribution to relational memory is well established, how hippocampal activity allows a partial cue to reactivate its associated information remains unclear.

In humans, evidence for the hippocampal role in relational memory comes primarily from neuroimaging studies (Davachi and Wagner, 2002; Giovanello et al., 2004; Prince et al., 2005; Davachi, 2006)). For example, hippocampal activity during encoding is greater when participants form associations among studied items than when they process items individually, and this activity predicts subsequent relational memory (Davachi and Wagner, 2002). Intracranial recordings further implicate hippocampal theta oscillations in the retrieval of associated information: hippocampal theta power increases before free-recall transitions between items studied at nearby locations (Herweg et al., 2020a) and before free-recall transitions of temporally and semantically similar items (Solomon et al., 2019). During free recall, however, participants conduct an internal, self-guided search of memory, making it difficult to separate item retrieval from associative retrieval. Cued recall, in which an external cue prompts recovery of its associated item, provides a more direct test of associative memory. During scene-cued recall of an object, for example, hippocampal neuronal firing increases and predicts reinstatement of the associated object representation in entorhinal cortex (Staresina et al., 2019), suggesting active hippocampal involvement in cue-guided reinstatement. Whether theta oscillations emerge during cued recall of associative information, and whether they are more strongly engaged than during retrieval that does not rely on an external associative cue, remains unknown.

Two factors have complicated the identification of theta-related memory effects in human electrophysiology. First, averaging across the traditionally defined theta range (∼3-8 Hz) may obscure frequency-specific effects, particularly when slow- and fast-theta activity show opposing patterns of association with memory. Slow (∼3 Hz) and fast (∼8 Hz) hippocampal theta have been proposed to support functionally dissociable processes (Pastötter and Bäuml, 2014; Goyal et al., 2020), with slow-theta power selectively elevated during successful encoding (Lega et al., 2012) and retrieval (Rudoler et al., 2023). Second, broadband changes in the aperiodic component of the power spectrum can confound the identification and quantification of narrowband oscillatory activity (Herweg et al., 2020b).

Here, we addressed these methodological challenges to test whether hippocampal slow-theta oscillations are specifically engaged during cue-guided associative retrieval. We examined two memory tasks in which retrieval was cued either by a verbal prompt (a verbal paired-associates task) or by a spatial landmark (a spatial delivery task). Because the spatial task included both free and cued recall of the same items, it allowed us to test directly whether the relationship between slow-theta activity and retrieval success differs between these retrieval conditions. Using IRASA to separate oscillatory activity from broadband shifts in the power spectrum, we identified a time- and frequency-specific slow-theta oscillation as a marker of cue-guided associative retrieval, extending previous observations of slow theta during free recall. Critically, slow-theta oscillations were more strongly engaged during cued than during free recall of the same information. Together, these findings identify hippocampal slow theta as a neural correlate of relational retrieval in humans.

## Materials and Methods

### Participants

Sixty-nine patients with medication-resistant epilepsy undergoing intracranial electroencephalography (iEEG) monitoring for seizure localization performed an episodic memory task. Participants were recruited through a multicenter consortium coordinated by the University of Pennsylvania, with data collected at Thomas Jefferson University Hospital, Emory University Hospital, the University of Texas Southwestern Medical Center, and Dartmouth-Hitchcock Medical Center. The study was conducted in accordance with institutional review board-approved protocols at each participating site, and all participants provided written informed consent. Electrode placement was determined solely by clinical needs.

Thirty-two participants (16 female; mean age = 38.4 ± 11.6 years, range = 20.7-62.6) contributed 60 sessions of the verbal paired-associates task (1.88 ± 1.01 sessions per participant; range = 1-4). Twenty-three participants contributed 88 left and 19 contributed 56 right hippocampal bipolar pairs; 10 had bilateral coverage and are included in both counts (Figure 1b).

**Figure 1.**
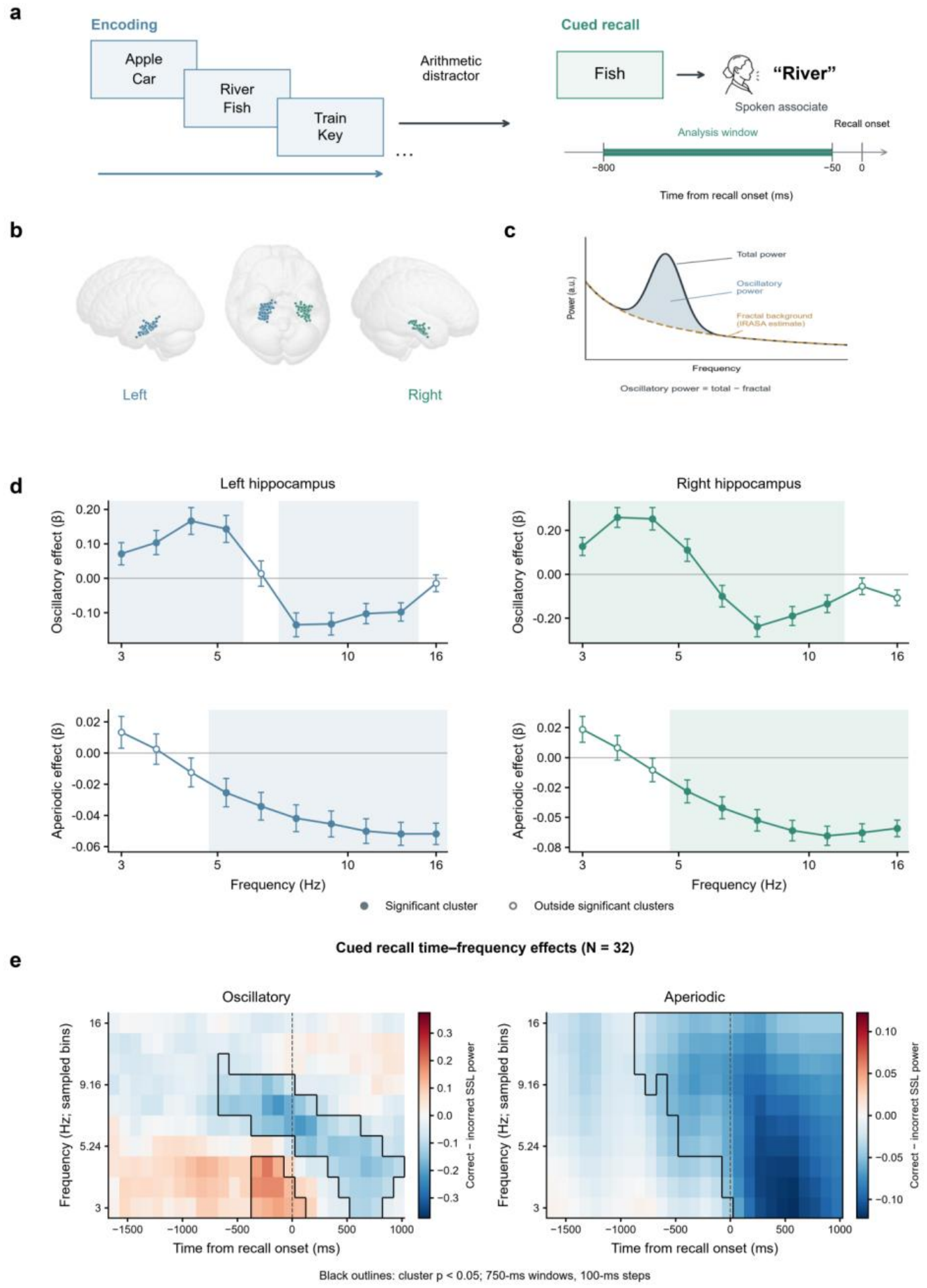
Hippocampal spectral correlates of successful cued recall in the verbal paired-associates task. **(a)** Task schematic. Participants studied word pairs and, after an arithmetic distractor task, were shown one word from each pair and recalled its partner aloud. The shaded bar marks the fixed analysis window (-800 to -50 ms relative to vocalization onset). **(b)** Hippocampal recording locations projected onto the MNI152 template (32 participants; 144 bipolar pairs: 88 left, 56 right). **(c)** Schematic of the IRASA decomposition: mixed (total) power, the estimated aperiodic (fractal) component, and the oscillatory residual. Curves are illustrative. **(d)** Correct-minus-incorrect mixed-model coefficients (β ± 1 SE) for oscillatory (top) and aperiodic (bottom) power in the left (n = 23 participants) and right (n = 19) hippocampus. Filled markers denote frequencies within significant clusters (cluster-based permutation test, 1,000 permutations, p < 0.05); open markers denote nonsignificant frequencies. **(e)** Time-resolved cued-recall effects (n = 32 participants) for oscillatory (left) and aperiodic (right) power. Colors show mean correct-minus-incorrect signed-log power, averaged across contacts, hemispheres, and sessions within each participant. Each column is a 750-ms window, plotted at its center (centers from −1,625 to +975 ms in 100-ms steps; total span −2,000 to +1,350 ms). The dashed line marks vocalization onset. Black outlines indicate clusters significant at p < 0.05 (two-sided test, 5,000 participant-level sign-flip permutations), corrected across time, frequency, and effect direction within each component.

Thirty-seven participants (15 female; mean age = 36.9 ± 10.6 years, range = 20.4-63.3) contributed 76 sessions of the spatial memory task (2.05 ± 1.20 sessions per participant; range = 1-6). Thirty participants contributed 112 left and 26 contributed 95 right hippocampal bipolar pairs; 19 had bilateral coverage and are included in both counts (Figure 2b).

**Figure 2.**
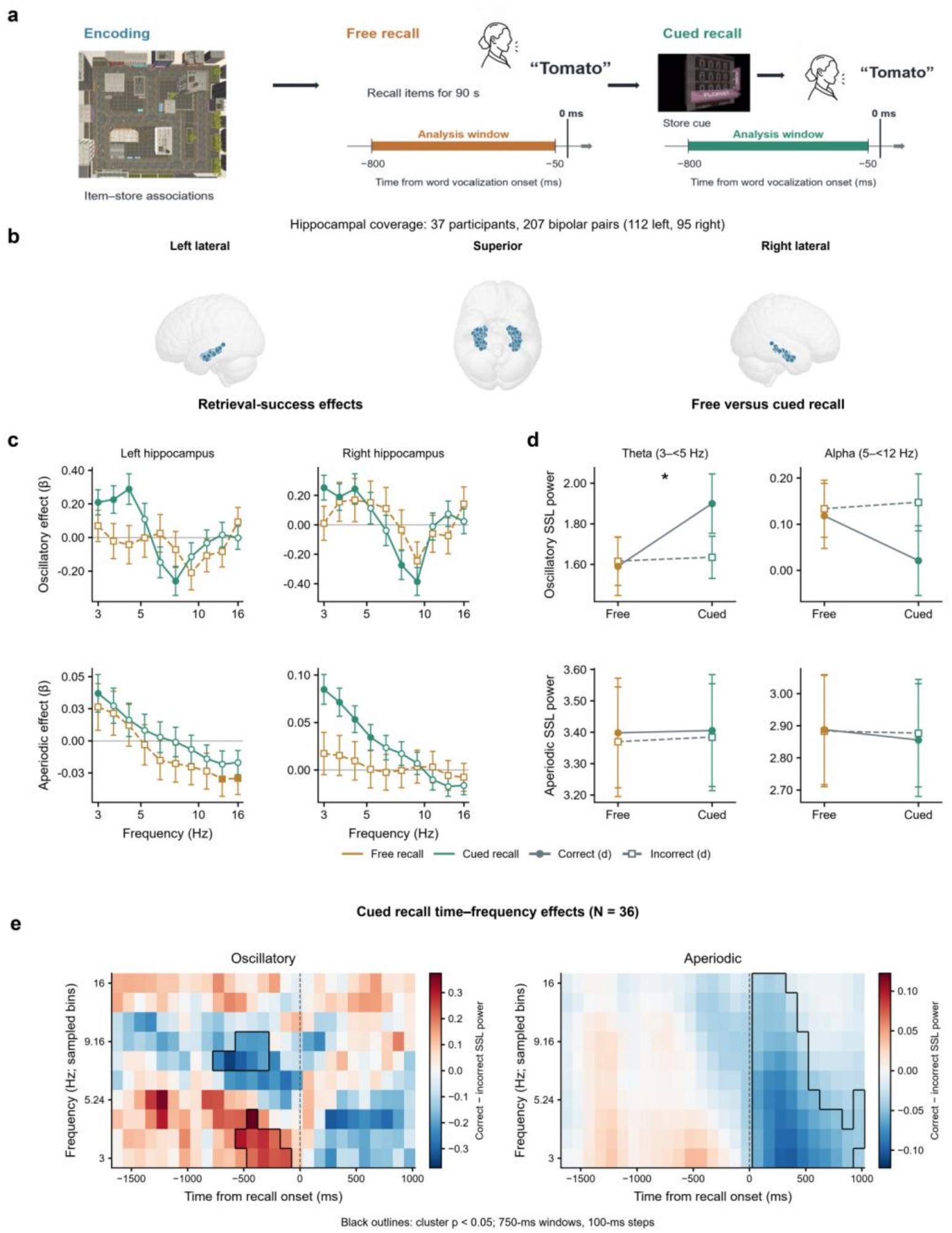
Hippocampal spectral effects during free and cued recall in the spatial memory task. **(a)** Task schematic. Participants delivered items to stores in a virtual town, then completed free recall followed by store-cued recall. The shaded bar marks the fixed analysis window (−800 to −50 ms relative to vocalization onset). **(b)** Hippocampal recording locations projected onto the MNI152 template (37 participants; 207 bipolar pairs: 112 left, 95 right). **(c)** Correct-minus-incorrect mixed-model coefficients (β ± 1 SE) for oscillatory and aperiodic power in the left and right hippocampus. Orange denotes free recall and green denotes cued recall. Filled markers denote frequencies within significant clusters (cluster-based permutation test, 1,000 permutations, p < 0.05); open markers denote nonsignificant frequencies. **(d)** Band-averaged power in the fixed window, pooled across hemispheres, for slow theta (3 ≤ f < 5 Hz; left column) and fast-theta/alpha (5 ≤ f < 12 Hz; right column). Rows show oscillatory and aperiodic power. Filled circles and solid lines indicate correct responses; open squares and dashed lines indicate incorrect responses. Values are participant means ± SEM. The asterisk marks the Recall_Success × RecallType interaction for oscillatory slow theta (p = 0.037). **(e)** Time-resolved cued-recall effects for oscillatory (left) and aperiodic (right) power. Colors show mean correct-minus-incorrect signed-log power, averaged across contacts, hemispheres, and sessions within each participant. Each column is a 750-ms window, plotted at its center (centers from −1,625 to +975 ms in 100-ms steps; total span −2,000 to +1,350 ms). The dashed line marks vocalization onset. Black outlines indicate clusters significant at p < 0.05 (two-sided test, 5,000 participant-level sign-flip permutations). Color scales match Figure 1e.

### Experimental Design

#### Verbal paired-associates task

Participants studied lists of six word pairs, each displayed vertically (one word above the other) at the center of the screen, with successive pairs presented 6 s apart (onset to onset). Words were drawn without replacement from a 300-word pool. After each list, participants completed a self-paced arithmetic distractor task (problems of the form X + Y + Z = ?, where X, Y, and Z were integers from 1 to 9) for at least 20 s. They were then shown one randomly selected word from each studied pair and asked to recall its partner aloud. Responses were audio-recorded and annotated offline.

#### Spatial memory task

Participants played the role of a courier, using a joystick to navigate a virtual town and deliver items to stores (Figure 2a). On-screen instructions named each target store (e.g., “Please find the Pizzeria”). On arrival, participants were shown the delivered item and instructed to remember the item-store association. Each list comprised 12 deliveries. After the final delivery, participants navigated to a thirteenth store, where the screen turned black and a row of asterisks signaled the start of free recall. A fixation cross then appeared, and participants recalled aloud, in any order, as many items from the list as possible. Free recall was followed by cued recall, in which images of the 12 visited stores were presented one at a time in random order, each preceded by an alerting tone. Participants recalled aloud the item delivered to each store. Responses in both phases were audio-recorded and annotated offline.

### Intracranial EEG Data Acquisition and Preprocessing

Intracranial electrophysiological recordings were acquired using depth electrodes with sampling rates ranging from 500 to 2,048 Hz. Electrode locations were identified from postimplantation CT or MRI scans and coregistered with each participant’s preimplantation MRI. Anatomical images were subsequently normalized to Montreal Neurological Institute (MNI) space using either Statistical Parametric Mapping (SPM; Wellcome Department of Cognitive Neurology) or Advanced Normalization Tools (ANTs; Avants et al., 2008). Electrode contacts were then assigned to anatomical regions based on their coordinates in MNI space. Analyses focused on contacts in the left or right hippocampus (CA1, CA2, CA3, dentate gyrus, and subiculum). Behavioral events were synchronized with electrophysiological recordings via timing pulses transmitted from the behavioral testing computer to the recording system. We rereferenced all signals to a bipolar montage (the voltage difference between adjacent contacts), which reduces shared noise and yields a more spatially localized measure of neural activity.

### Spectral Decomposition

To separate oscillatory activity from the broadband aperiodic (1/f) component of the power spectrum, we applied irregular-resampling auto-spectral analysis (IRASA; Wen and Liu, 2016). IRASA exploits the scale-free property of aperiodic activity: resampling the signal by non-integer factors shifts oscillatory peaks in frequency but leaves the aperiodic component unchanged. For each resampling factor, the geometric mean of the up- and downsampled power spectra is computed, and the median across factors provides the aperiodic estimate. The oscillatory component is the residual after subtracting this estimate from the original power spectrum (see Wen and Liu, 2016, for details).

For each annotated retrieval event, we analyzed the pre-retrieval epoch from −800 to −50 ms relative to vocalization onset, using 19 resampling factors from 1.1 to 2.0 in increments of 0.05, as recommended by Wen and Liu (2016) and used by Rudoler et al. (2023). Both components were transformed with a signed logarithm, SSL(P) = sign(P) × log_10_(1 + |P|), which preserves the sign of the oscillatory residual, including negative values indicating power below the aperiodic estimate. We evaluated power at 10 logarithmically spaced frequencies between 3 and 16 Hz. IRASA was applied separately to each retrieval event and bipolar pair, and estimates were averaged across pairs within each event and hemisphere.

### Statistical analyses

#### Frequency-Resolved Retrieval Success Effects

To identify oscillatory signatures of free and cued retrieval, we compared spectral power before successful and unsuccessful recall events. A successful free recall was the recall of an item from the current list; a successful cued recall was the recall of the item associated with the cue. Unsuccessful free-recall events included intrusions (items from previous lists or items that had never been presented) and nonword vocalizations. Unsuccessful cued-recall events were responses in which the recalled item was not the one associated with the cue. By comparing successful and unsuccessful vocal responses, while excluding quiet deliberation periods, the analysis controlled for speech-related activity and helped isolate neural activity associated with retrieval success. For each recall condition, we included only sessions with at least one correct and one incorrect response available for time–frequency analysis. In the verbal task, 32 participants contributed 59 cued-recall sessions. In the spatial task, 36 participants contributed 75 cued-recall sessions, and 35 participants contributed 72 free-recall sessions.

For each task (verbal or spatial), recall type (free or cued), hemisphere (left or right), spectral component (oscillatory or aperiodic), and frequency, we fitted a linear mixed-effects model of the form:

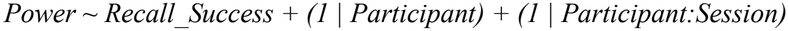

This model accounts for the hierarchical structure of the data, with trials nested within sessions, and sessions nested within participants. For each recall type, sessions lacking at least one correct and one incorrect response were excluded. Cluster-based permutation tests (Maris and Oostenveld, 2007) were used to assess frequency-localized effects. Test statistics were calculated as t = β/SE. Adjacent frequency bins exceeding t > 2 or t < −2 formed positive and negative clusters, respectively, and cluster mass was defined as the sum of t-values within a cluster. Significance was assessed using 1,000 permutations in which outcome labels were shuffled within participant-session combinations while preserving condition counts. The largest positive and negative cluster masses from each permutation formed separate null distributions. Cluster p-values were estimated as (1 + the number of permutations with a cluster mass at least as extreme as the observed mass)/1,001, with significance evaluated at p < 0.05.

#### Time-frequency analysis

To characterize the time course of retrieval-success effects, we computed time–frequency spectra using a sliding window.

We used 27 overlapping 750-ms windows, with centers spaced 100 ms apart, ranging from −1,625 to +975 ms relative to vocalization onset. These windows covered the interval from −2,000 to +1,350 ms and were selected to exclude preceding vocalizations. As in the fixed-window analysis, power was evaluated at 10 logarithmically spaced frequencies between 3 and 16 Hz. IRASA was applied separately to each retrieval event and bipolar contact. Signed-log power estimates were then averaged across contacts within each participant and hemisphere. For each participant, we calculated a retrieval-success contrast map by subtracting the mean power for incorrect responses from that for correct responses at each time-frequency bin.

Group-level effects were assessed using two-sided cluster-based permutation tests with 5,000 Monte Carlo permutations. At each time-frequency bin, a one-sample t-test evaluated whether participant-level contrast values differed from zero. Suprathreshold bins were grouped into clusters based on adjacency along the time and frequency dimensions, separately for positive and negative t-values. Cluster mass was defined as the sum of the absolute t-values within each cluster. To generate the permutation null distribution, the sign of each participant’s entire contrast map was randomly flipped, applying the same sign reversal across all time-frequency bins to preserve the within-participant dependency structure. For each permutation, the largest cluster mass across positive and negative clusters was retained. This yielded a single null distribution incorporating both directions of the effect. Cluster-level p-values were calculated as (1 + k) / 5,001, where k denotes the number of permutations in which the maximum cluster mass was greater than or equal to the observed cluster mass. Null distributions were generated separately for the oscillatory and aperiodic components within each task.

#### Band-averaged analyses

To compare retrieval-success effects between free and cued recall in the spatial task, we averaged power from the fixed −800 to −50 ms window within the slow-theta (3 ≤ f < 5 Hz) and fast-theta/alpha (5 ≤ f < 12 Hz) bands. Band-averaged power was modeled as:

Power ∼ Recall_Success × RecallType + (1 | Participant) + (1 | Participant:Session) + (1 | Participant:Hemisphere). This model included random intercepts for participants, sessions nested within participants, and hemispheres nested within participants. Because cued recall requires recovery of a specific cue–target association whereas free recall does not, we predicted that the relationship between slow-theta power and retrieval success would be stronger during cued recall. The Recall_Success × RecallType interaction for oscillatory slow theta was therefore the primary test. Equivalent models for fast-theta/alpha oscillatory power and for aperiodic power served as secondary, exploratory analyses.

Additional models examined hemisphere-specific effects by testing the Recall_Success × RecallType × Hemisphere interaction. To decompose the slow-theta interaction, we compared cued and free recall in separate mixed-effects models for correct and incorrect responses.

To test whether the cued-recall slow-theta effect extended beyond item accessibility, we repeated the analysis using only items correctly recalled during free recall. Because these items were demonstrably accessible, this analysis provides a more stringent test of whether slow theta tracks retrieval of the specific item-store association.

## Results

### Behavioral Results

#### Verbal paired-associates task

Mean cued-recall accuracy was 33.4% (SEM = 4.4%). Electrophysiological analyses included 2,933 correct and 5,561 incorrect responses (31% of incorrect responses were intrusions and 69% were nonword vocalizations). The first spoken response began, on average, 1.73 s after cue onset (SD = 0.79 s; 95% CI [1.54, 1.96]).

#### Spatial memory task

Mean recall accuracy was 35.5% during free recall (979 items) and 39.8% during cued recall (1,098 items). Electrophysiological analyses included 1,011 correct and 691 incorrect free-recall responses (17% intrusions, 83% nonword vocalizations) and 1,103 correct and 2,099 incorrect cued-recall responses (20% intrusions, 80% nonword vocalizations).^1^ The mean interval between successive deliveries, reflecting navigation time during encoding, was 39.40 s (SD = 22.98 s; 95% CI [36.77, 42.71]).

### Verbal cue-guided retrieval is accompanied by slow-theta oscillations

Successful cued recall in the verbal paired-associates task was accompanied by increased hippocampal slow-theta oscillatory power (3-5 Hz) in both hemispheres (cluster-based permutation tests, both p = 0.001; Figure 1d). Concurrently, fast-theta/alpha oscillatory power decreased in the left (8-13 Hz) and right (6-11 Hz) hippocampus, and aperiodic power decreased across 5-16 Hz in both hemispheres (all cluster p = 0.001). This combination of a slow-theta increase and a fast-theta/alpha decrease matches the spectral pattern previously reported for successful encoding and retrieval in free recall (Lega et al., 2012; Herweg et al., 2020b; Katerman et al., 2022; Rudoler et al., 2023).

We next examined the time course of these effects by comparing correct and incorrect responses across successive windows aligned to vocalization onset (Figure 1e). Slow-theta power (3-4 Hz) increased within a temporally restricted cluster (window centers -325 to +75 ms; p = 0.022). In contrast, an oscillatory power reduction extended from window centers -625 to +975 ms (p = 0.0002); this cluster spanned 3-11 Hz overall, but its frequency extent varied over time. Aperiodic power also decreased across 3-16 Hz, with a significant cluster from -825 to +975 ms (p = 0.0004). Thus, slow-theta synchronization was confined to the moments preceding recall, whereas reductions in higher-frequency oscillatory and aperiodic power were sustained through vocalization.

### Spatial cue-guided retrieval is accompanied by slow-theta oscillations

We next asked whether this slow-theta effect generalized to the spatial task, in which images of stores served as cues. As in the verbal task, correct cued responses were preceded by increased slow-theta oscillatory power at 3-4 Hz in both the left (cluster p = 0.001) and right (cluster p = 0.003) hippocampus, along with reduced alpha power at 8 Hz in the left (p = 0.029) and 8-9 Hz in the right (p = 0.008) hippocampus. Successful cued recall was also associated with increased low-frequency aperiodic power, at 3 Hz in the left (p = 0.029) and 3-5 Hz in the right (p = 0.007) hippocampus. This aperiodic increase, most evident in the right hippocampus, may help explain why studies that did not separate oscillatory from aperiodic activity have detected theta effects more readily in spatial than in verbal tasks (Herweg et al., 2020b).

The time-resolved analysis revealed temporal specificity similar to that in the verbal task: slow-theta oscillatory power (3-4 Hz) increased immediately before spatially cued recall (window centers −525 to −125 ms; p = 0.019; Figure 2e). Fast-theta/alpha oscillatory power decreased at 7-9 Hz in windows centered -725 to -325 ms (p = 0.032). Aperiodic power decreased across 3-16 Hz only after vocalization onset (window centers +75 to +975 ms; p = 0.003), again indicating that the pre-retrieval effect was specific to slow-theta oscillations rather than to aperiodic power.

### Slow-theta synchronization is stronger during cue-guided than free recall

We next asked whether slow-theta oscillations also accompany successful free recall, which in the spatial task preceded cued recall of the same items. During free recall, slow-theta oscillatory power did not reliably increase before correct responses: no positive cluster exceeded the cluster-forming threshold (t > 2) in either the left or right hippocampus (Figure 2c). Likewise, the time-frequency analysis revealed no slow-theta cluster before vocalization (Supplementary Figure S1); the only positive slow-theta cluster, a single bin at 3 Hz centered +975 ms after vocalization, was not significant (cluster-corrected p = 0.998). The only significant free-recall effect was a decrease in left hippocampal aperiodic power at 13-16 Hz (cluster p = 0.038; Figure 2c).

To test directly whether the slow-theta retrieval-success effect depends on recall type, we examined the planned Recall_Success × RecallType interaction on oscillatory slow-theta power (3 ≤ f < 5 Hz; Figure 2d). The interaction was significant (β = 0.159, SE = 0.076, 95% CI [0.010, 0.308], p = 0.037). Post hoc comparisons showed that slow-theta power was higher during cued than free recall for correct responses (β = 0.241, 95% CI [0.137, 0.345], p < 0.001) but not for incorrect responses (β = 0.086, 95% CI [-0.022, 0.194], p = 0.117). The interaction did not differ between hemispheres (three-way interaction β = 0.151, 95% CI [-0.148, 0.450], p = 0.323). No such interaction was found for fast-theta/alpha oscillatory power (5 ≤ f < 12 Hz; β = −0.036, 95% CI [-0.120, 0.047], p = 0.394) or for aperiodic power (slow theta, p = 0.291; fast theta/alpha, p = 0.931). Thus, among the spectral measures examined, only oscillatory slow theta distinguished retrieval-success effects in cued versus free recall.

Finally, we asked whether the cued-recall slow-theta effect held for items that were already accessible, having been correctly recalled during free recall. Because accessibility of these items had been demonstrated, this analysis isolates the contribution of retrieving the specific item-store association. Of the 979 items correctly recalled during free recall, 694 (71%) were also correctly recalled during cued recall. For these items, slow-theta oscillatory power was higher during cued than during free recall (model contrast β = 0.217, 95% CI [0.092, 0.341], p < 0.001). Moreover, among items previously recalled during free recall, slow-theta power was higher before correct (n = 694) than incorrect (n = 272) cued responses (β = 0.247, 95% CI [0.079, 0.416], p = 0.004).

## Discussion

Relational binding is crucial for episodic memory retrieval, in which individual elements of an experience must be linked to recover its broader context. Here, we asked whether hippocampal theta activity provides a specific neural correlate of relational retrieval. Using intracranial recordings in human patients, we identified hippocampal slow-theta oscillations (3 ≤ f < 5 Hz) as a correlate of successful cue-guided associative retrieval. This effect was frequency- and time-specific, emerging within the ∼500 ms before recall and subsiding around vocalization onset. Slow-theta increases were observed in both verbal and spatial cue-guided memory tasks and were stronger during cued recall, which requires retrieval of a specific item from an associated cue, than during free recall of the same items, even for items that had already been recalled. Together, these findings suggest that hippocampal slow-theta activity is preferentially engaged during successful cue-guided associative retrieval.

Cued and free recall differ in what counts as a successful response. In free recall, any studied item qualifies, whereas a store cue specifies a single target that can be recovered only through its association with the cue. Recovering that target may rely on hippocampal pattern completion, in which a partial input reinstates an associated representation (Marr, 1971; O’Reilly and McClelland, 1994; Norman and O’Reilly, 2003). Human single-neuron recordings support hippocampal involvement in this process: during successful scene-cued recall, hippocampal firing predicts the fidelity with which the associated item is reinstated in entorhinal cortex (Staresina et al., 2019). In animal models, theta organizes hippocampal firing into temporally structured assemblies, providing a framework for linking distinct representations (Buzsáki, 2002; Buzsáki and Moser, 2013). The timing of the slow-theta effect observed here, rising before a correct response and subsiding at its onset, is consistent with a contribution to the recovery of target representations rather than to response production. Testing this hypothesis directly, though, will require measures of target-specific reinstatement.

Successful cued retrieval was further accompanied by a spectral pattern resembling that previously reported for successful encoding and free recall, with a slow-theta increase and a fast-theta/alpha decrease (Lega et al., 2012; Herweg et al., 2020b; Katerman et al., 2022; Rudoler et al., 2023). In contrast, and unlike previous reports of slow-theta increases before successful free recall (Rudoler et al., 2023), we found no comparable slow-theta effect during the free-recall phase. Two factors may account for this difference. First, free recall imposes no explicit associative demand, producing successful recalls that may combine both associative- and non-associative-guided retrieval. Associative retrieval in free recall can be inferred from the transitions between recalled items, which often exhibit temporal (Kahana, 1996; Howard and Kahana, 2002) and spatial (Miller et al., 2013) clustering of successive recalls. Indeed, hippocampal theta was specifically found to track these context-guided transitions, increasing before recall of items studied at nearby locations (Herweg et al., 2020a) and items studied together in time or sharing higher semantic similarity (Solomon et al., 2019). If slow-theta indexes associative retrieval specifically, then a contrast that pools all correct free recalls, regardless of how strongly each was guided by context, would dilute the slow-theta effect.

Differences in task structure may also have contributed to the absence of a slow-theta effect during free recall. During the spatial task, participants navigated between stores in a virtual town, resulting in long and variable intervals between successive deliveries (39 s on average). While filled intervals between study items do not by themselves abolish temporal contiguity in free recall (Howard and Kahana, 1999), the present navigation design may have acted as a context shift that segmented the study list, therefore reducing the proportion of free recalls guided by associations among study items.

In line with prior studies, fast-theta/alpha oscillatory power decreased before correct cued responses in both the verbal and spatial tasks. Alpha decreases are among the most consistent electrophysiological correlates of successful memory retrieval (Hanslmayr et al., 2016; Staresina et al., 2016; Griffiths et al., 2019). By separating oscillatory and aperiodic components, we show that successful cued recall is accompanied by a narrowband decrease in hippocampal alpha. Unlike the slow-theta effect, this effect did not differ between cued and free recall (p = 0.394). Alpha desynchronization is thought to increase the information-carrying capacity of neural populations, allowing richer representation of retrieved content (Hanslmayr et al., 2016; Griffiths et al., 2019). Hanslmayr et al. (2016) proposed a division of labor in which hippocampal theta synchronization binds episodic elements whereas neocortical alpha/beta desynchronization represents mnemonic content. Our results are broadly consistent with this framework, although both signals were recorded within the hippocampus: slow-theta effects depended on recall type and were strongest when an external cue specified the association to be recovered, whereas the alpha decrease did not differ reliably between recall types. This dissociation suggests that alpha desynchronization reflects memory recovery more generally, whereas slow-theta synchronization is preferentially engaged by associative retrieval.

Several limitations should be considered when interpreting these findings. First, because free recall always preceded cued recall in the present study design, the stronger slow-theta effect during cued recall could reflect repeated retrieval of the same targets rather than a difference between retrieval conditions. However, several findings argue against this interpretation: 1) slow-theta power was higher before correct cued responses even for items not recalled during free recall, indicating that the effect does not require prior retrieval (Supplementary Results). 2) For items correctly recalled in both phases, slow-theta power was higher during cued than during free recall, so the cued-recall increase cannot be attributed to a difference in item accessibility. 3) Slow-theta power was higher during cued recall than during free recall for correct responses but not for incorrect responses. Nonspecific differences between phases, such as fatigue, task familiarity, or signal drift, would be expected to affect correct and incorrect responses alike.

Second, the spatial free recall phase yielded fewer responses (1,011 correct and 691 incorrect) than cued recall (1,103 correct and 2,099 incorrect), which may have reduced sensitivity to a retrieval-success effect during free recall. The cued-recall effect, however, remained significant in the analysis restricted to previously recalled items (694 correct and 272 incorrect responses), which included fewer responses than the free-recall analysis. This suggests that the absence of a free-recall effect is unlikely to reflect sample size alone, although it does not establish equivalent statistical power across recall types.

Finally, we did not directly measure reinstatement of individual items or store contexts. The observed slow-theta effect therefore indicates an association with successful cue-guided retrieval, not direct evidence that slow theta enables recovery of specific cue-target associations. Determining whether hippocampal slow theta tracks the reinstatement of target-specific information will require relating trial-by-trial theta activity to independent neural measures of item- or context-specific representations, and causal manipulations, such as direct brain stimulation, will be needed to establish its role in memory reinstatement.

Overall, the present study shows that, across verbal and spatial tasks, hippocampal slow-theta oscillations increased in the moments preceding successful cue-guided retrieval. In the spatial task, this retrieval-success effect was stronger during cued than during free recall of the same items, supporting a preferential role for hippocampal slow theta in associative retrieval rather than in retrieval success alone.

## Supplementary Results

### Prior free recall and subsequent store-cued retrieval

To test whether prior item retrieval influenced the cued-recall slow-theta effect, we examined whether the difference in hippocampal oscillatory slow-theta power between correct and incorrect cued responses depended on whether the item had already been recalled during the free-recall phase. We fitted a linear mixed-effects model with fixed effects for cued-recall outcome, prior free-recall outcome, and their interaction, random intercepts for participants and sessions nested within participants, and independent participant-level random slopes for both predictors and their interaction.

Oscillatory slow-theta power was higher before correct than incorrect cued responses both for items previously recalled during free recall (β = 0.247, 95% CI [0.079, 0.416], p = 0.004) and for items not previously recalled (β = 0.285, 95% CI [0.133, 0.436], p < 0.001). The effect did not differ reliably by prior recall status (interaction β = −0.037, 95% CI [−0.261, 0.187], p = 0.744).

**Supplementary Figure S1.**
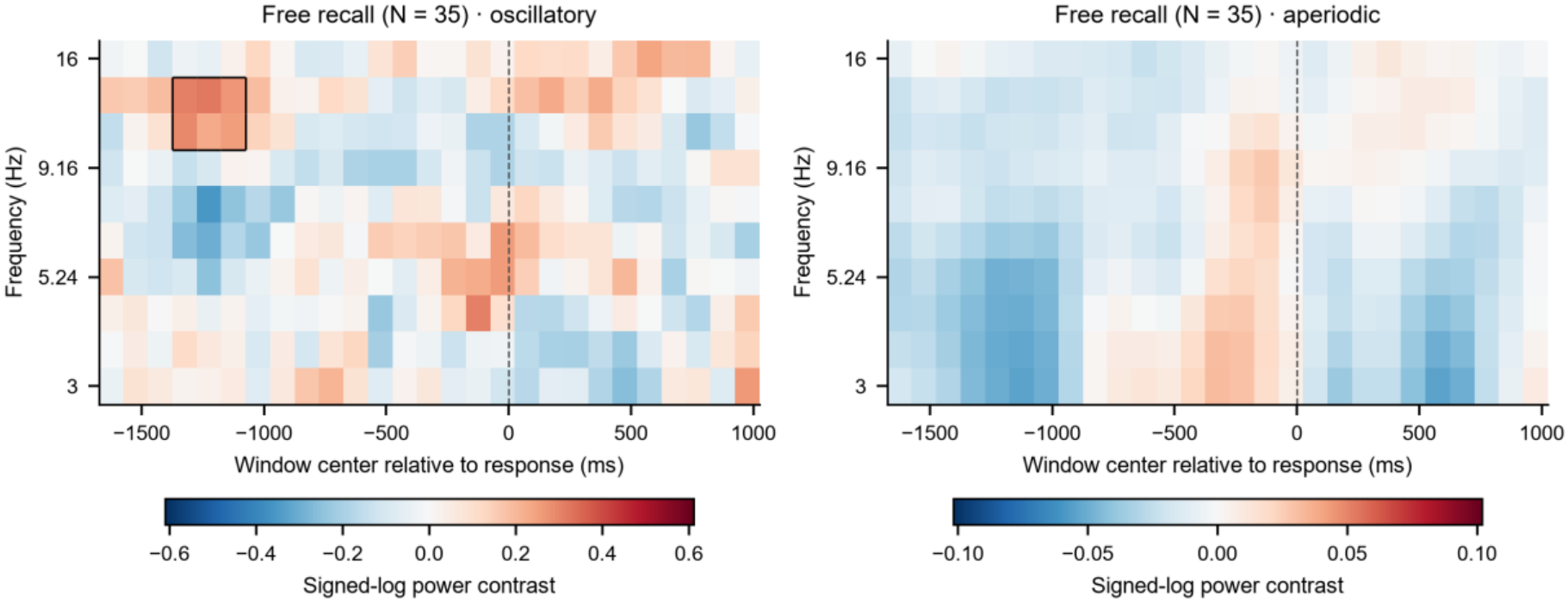
Time-resolved retrieval-success effects during spatial free recall. Mean correct-minus-incorrect spatial free-recall responses (n = 35 participants) for oscillatory (left) and aperiodic (right) power, averaged across contacts, hemispheres, and sessions within each participant. Each column is a 750-ms window plotted at its center (centers from −1,625 to +975 ms in 100-ms steps), relative to vocalization onset (dashed line). Black outlines indicate clusters significant at p < 0.05 (two-sided test, 5,000 participant-level sign-flip permutations). Color scales match Figures 1e and 2e.

## Declaration of generative AI use

The authors used Claude (Anthropic) and Codex (OpenAI) to edit and format the manuscript, assemble figures, organize the analysis code, and check reported results against analysis notebook outputs. The authors reviewed and edited the AI-assisted content and take responsibility for the final manuscript.

## Footnotes

1 The numbers of correct responses exceed the numbers of correctly recalled items (979 in free recall and 1,098 in cued recall) because repeated correct recalls of the same item were included in the EEG analyses.

